# Spatial and temporal control of cell death drives Arabidopsis root cap turnover while maintaining organ integrity

**DOI:** 10.64898/2026.11.27.767370

**Authors:** Matthias Van Durme, Qiangnan Feng, Rafael Andrade Buono, Vera Goosens, Sona V. Bukovcakova, Pavlína Mikulková, Sören Strauss, Freya De Winter, Tereza Vavrdova, Dominique Audenaert, Karel Říha, Richard S. Smith, Matyáš Fendrych, Robert P. Kumpf, Moritz K. Nowack

**Author notes:** These authors contributed equally to the manuscript (Matthias Van Durme, Qiangnan Feng, Rafael Andrade Buono, Robert P. Kumpf).

## Abstract

The root cap is a specialized organ in land plants that maintains its position at the growing root tip by continuous cellular turnover. In the model plant *Arabidopsis thaliana*, new root cap cells are generated by specific stem cells, and terminally differentiated cells are eliminated by programmed cell death (PCD) and cell sloughing to maintain root cap homeostasis. Here, we present a comprehensive four-dimensional morphometric analysis of root cap formation, differentiation, and turnover. We show that generation and degeneration of root cap layers is balanced by two distinct PCD processes. In addition to the well-characterized continuous PCD of individual lateral root cap cells at the edge of the meristematic zone, the root cap periodically switches over to a divergent “runaway” PCD pattern. This runaway PCD rapidly spreads over the outermost root cap layer, eliminating the entire layer with the exception of columella root cap cells that are disposed of by cell sloughing. We demonstrate that the NAC transcription factor SOMBRERO promotes runaway PCD, explaining the accumulation of excess root cap layers in *sombrero* mutants. Causing premature runaway PCD triggers formative regeneration divisions in meristematic epidermal cells, disrupting epidermal patterning and root growth. Together, our findings reveal that temporal coordination of distinct PCD processes links root cap homeostasis to meristem function.

## Introduction

The root cap is a specialized organ at the tip of the growing root, fulfilling a plethora of functions including sensing environmental cues for directional root growth, and communicating with biotic and abiotic rhizosphere factors to optimize root function and plant health (Pitsili and Nowack, 2026; Vahldick et al., 2024). The root cap is an unusual plant organ in that it combines indeterminate growth with a determinate organ size. Typical plant organs show either indeterminate growth, like the root and the shoot that will increase their size as long at the meristematic stem cell niche is active; or determinate growth, in which cell proliferation ceases after a specific period and a lateral organ of determinate size like a leaf or a floral organ is formed (Lin and Irish, 2025). In the root cap, however, new cells are continuously generated by the root stem cell nice, while the root cap organ size remains roughly constant.

Root cap size homeostasis can only be achieved by balancing the generation of new root cap cells with a disposal of old root cap cells. In plant species with a so-called “open” root meristem arrangement, this disposal is realized by cell wall degradation and release of numerous root-cap derived “border cells” into the root-surrounding rhizosphere (Rost, 2011). In the model plant *Arabidopsis thaliana* (Arabidopsis), and in other plant taxa with a “closed” meristem organization, only few “border-like” cells are released (Durand et al., 2009), and most of the root cap cells are removed by a programmed cell death (PCD) process (Ganesh et al., 2022; Kumpf and Nowack, 2015).

The Arabidopsis root cap consists of two distinct tissues that form coherent layers surrounding the root tip (Figure 1A): The columella tissue is formed by columella stem cells distal below the quiescent centre and is located at the very root tip. The “lateral root cap” (LRC) tissue is formed by epidermis/LRC stem cells that form a ring around the columella stem cells and produce the epidermis as well as the LRC that flanks the columella and the epidermal cells in the meristematic region (Van Norman, 2016). Formative divisions of columella and epidermis/LRC cells are coordinated, iteratively forming new coherent root cap layers that displace overlying older root cap layers towards the root periphery (Figure 1A). In the columella part of each layer, cell differentiation occurs immediately after formative division, marked by the production of starch-containing statoliths involved in gravity perception (Pardal and Heidstra, 2021). By contrast, young LRC cells first undergo anticlinal amplifying divisions while they are displaced upwards alongside their epidermal neighbours, before they terminally differentiate at the start of the root elongation zone. Here, the epidermal cells start to elongate, while their distal LRC neighbours undergo a PCD process, followed by rapid corpse clearance on the root surface (Figure 1A) (Fendrych et al., 2014; Wang et al., 2024). This PCD process “trims” the LRC to restrict its extent to the meristematic zone (Yadav and Helariutta, 2014). Proximal LRC cells and adjacent columella cells, by contrast, degrade their cell walls and are released as package of “border-like” cells into the rhizosphere (Kumar and Iyer-Pascuzzi, 2020), undergoing PCD during and after the shedding process (Figure 1A) (Huysmans et al., 2018).

**Figure 1:**
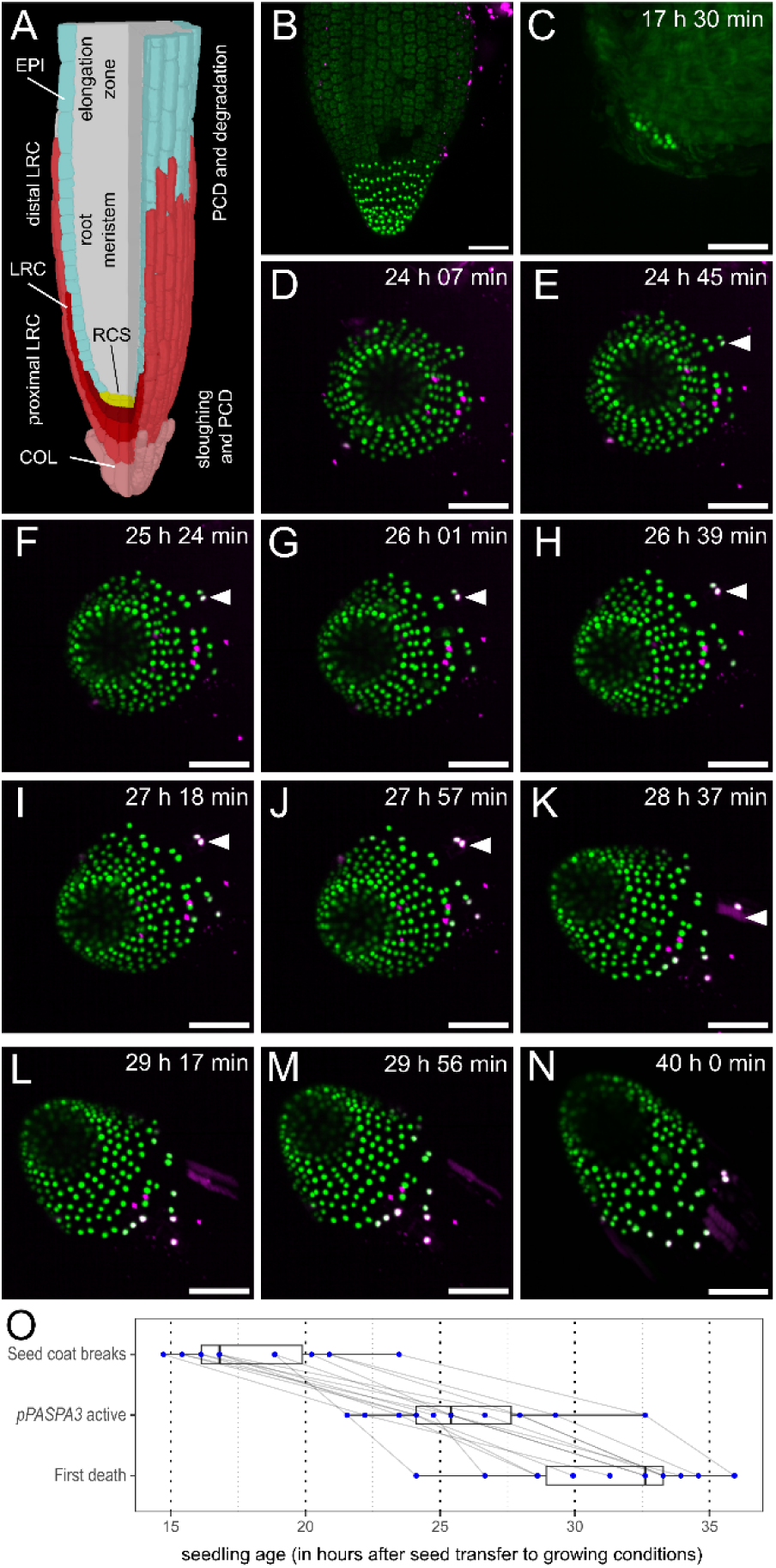
PCD preparation and execution starts post-germination. (A) MorphoGraphX model of the root tip of a 5-day old Arabidopsis seedling. Root cap stem cells (RCS) in yellow; epidermis (EPI) in blue, columella (COL) and lateral root cap (LRC) layers in shades of red from darker red (younger layers) to lighter red (older layers). (B) Mature embryo excised from ripe, imbibed seeds carrying *pSMB::NLS-GFP and pPASPA3::NLS-tdTomato*. Note that there is no co-localization of NLS-GFP (bright green nuclear signals in root cap cells) and NLS-tdTomato (magenta) suggesting dPCD preparation is not yet initiated in the embryonic root cap. Scale bar: 50 µm. (C-N) Time-course imaging of germinating seeds and developing seedlings of the same line as in (A) reveals that *PASPA3* (*pPASPA3::NLS-tdTomato*, magenta) expression precedes the first cell death in the root cap (*pSMB::NLS-GFP*, green) post-germination. C) The radicle begins to break through the seed coat. D-N) Following time points reveal the fate of the first LRC cells to undergo dPCD (arrowheads). The first death always occurs near the root elongation zone. Around 24 hours after the start of the experiment *PASPA3* is first expressed, about 4 hours later the nuclear signal dissolves thus marking the death of the cell. Scale bar: 50 µm. (O) Timeline of events after seeds were transferred to growing conditions (in hours). Blue dots represent data points from individual seedlings connected by lines (n = 14). Boxes contain the middle 50 percent of the data with a black bar indicating the median, error bars visualize the data spread.

Root cap PCD is controlled by a suite of transcription factors, including the NAC transcription factors SOMBRERO (SMB), ANAC046, and ANAC087 (Fendrych et al., 2014; Huysmans et al., 2018), as well as other transcription factors, for instance the C2H2 zinc finger proteins ZINC FINGER OF ARABIDOPSIS THALIANA (Feng et al., 2023; Song et al., 2020). In the columella, SMB and the closely related BEARSKIN1 (BRN1) and BRN2 promote expression of cell wall-remodeling genes, including a polygalacturonase that facilitates cell detachment of border-like cells (Bennett et al., 2010; Kamiya et al., 2016). Also the IDA-LIKE1 – HAESA-LIKE2 peptide/receptor module has been shown to coordinate the timing of cell separation with the formation of new layers (Shi et al., 2018).

However, it has remained unclear how LRC PCD and columella sloughing are coordinated to achieve a regulated turnover of root cap layers while maintaining root cap organ size and integrity. Here we provide a comprehensive three-dimensional morphometric analysis of the root cap organ over time based on live-cell imaging of growing roots. Our data reveal the existence of periodic “runaway” PCD events that integrate the established LRC “trimming” PCD at the end of the meristem with the sloughing of columella root cap cells. We show that this runaway cell death is promoted by SMB, and that a precise control of runaway PCD is important to prevent a regeneration reaction in the meristematic epidermis that can disturb root morphogenesis.

## Results

### PCD preparation and execution in the root cap starts after germination

To create a comprehensive timeline of root cap cell layer turn-over, we first determined the developmental timing of root cap PCD onset after germination. In plants, PCD depends on transcriptional reprogramming as cells prepare for PCD execution by accumulating proteins involved not only in cell death execution but also post-mortem corpse clearance (Cubria-Radio and Nowack, 2019). The PUTATIVE ASPARTIC PROTEINASE A3 (PASPA3), is known to be specifically expressed prior to PCD (Fendrych et al., 2014; Olvera-Carrillo et al., 2015). To investigate when root cap cells start to prepare for PCD relative to acquiring root cap cell fate, we crossed a *pPASPA3::NLS-tdTomato* line (Xuan et al., 2016) with the root cap-specific *pSMB::NLS-GFP* marker line (Bennett et al., 2010). Consistent with previous reports, in the mature Arabidopsis embryo the root cap consisted of two cell layers that specifically expressed the SMB reporter (Willemsen et al., 2008). *pPASPA3*, however, was not active in any part of the root cap indicating that embryonic root cap cells were not yet actively preparing to undergo PCD (Figure 1B).

Next, we used an OPERA Phenix high-content screening platform to automatically monitor germination and early root development (Figure 1C-N). Under our growth conditions, the radicle started to break through the seed coat at a median value of 17 HAT (hours after transferring the seeds from stratification at 4 degrees in the dark to growing conditions of continuous light at 22 degrees Celsius) (Figure 1C, O). About eight hours later, the first distal-most LRC cells began to express *PASPA3* (Figure 1E-J, arrowheads). The first PCD execution followed another six hours later, as evidenced by change from the focused nuclear signal to a cytosolic signal (Figure 1K arrowhead, Movie 1), visualizing the PCD hallmark of nuclear envelope breakdown (Wang et al., 2024). The absolute timing of radicle emergence, onset of *PASPA3* expression, and the first cell death is variable in between different seedlings, but relative timing of these events is reproducible (Figure 1O).

To follow further root cap development in their natural vertical orientation, we used a vertically mounted Zeiss LSM900 confocal laser scanning microscope (CLSM), imaging growth in specific microscopy chambers using a tip-tracking software as previously described (Vukasinovic et al., 2025). We mounted *pPASPA3::NLS-tdTomato pSMB::NLS-GFP* seedlings, as well as the tonoplast integrity marker *pPASPA3::ToIM* (Fendrych et al., 2014) seedlings starting at about 65 HAT and imaged them for a time course of 48 hours. In the beginning, cells increased *pPASPA3* expression as they approached the distal end of the LRC, and finally always the most distal cell of each LRC cell file underwent PCD as evidenced by the PCD hallmarks of nuclear envelope breakdown (Figure 2A-B, Movie 2) and vacuolar collapse (Figure 2F, Movie 3). However, starting around 75 HAT, the PCD pattern started to change: in addition to distal-most LRC cells, also more proximally located LRC cells started to express *pPASPA3*, followed by cell death execution events dispersed over the outer LRC layer (Figure 2 C-E, G-J, Movies 2 and 3). This “runaway PCD” slowed down towards the columella root cap, which finally was shed as an intact layer around 120 HAT (Figure 2J). As described before (Feng et al., 2022; Huysmans et al., 2018), PCD continued during and after this shedding process, terminating the viability of detached columella cells (Movie 3).

**Figure 2:**
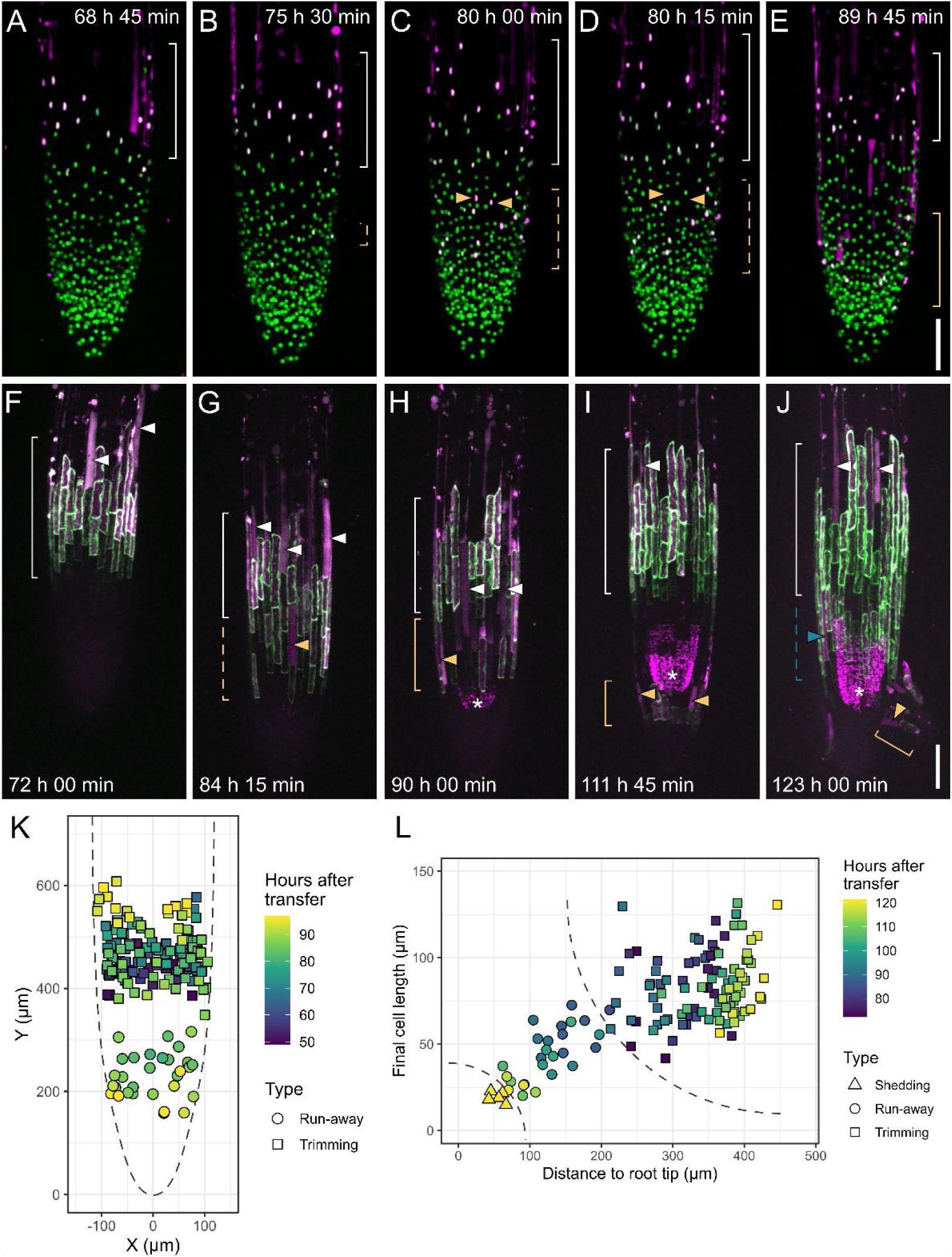
Root cap layers are removed through trimming cell death, runaway cell death and shedding. (A-E) Time course of a root tip expressing the root cap reporter *pSMB::NLS-GFP* (green) and the PCD reporter *pPASPA3::NLS-tdTomato* (magenta). (A-B) Until about 72 HAT, only the cells near the elongation zone are removed by trimming PCD (white bracket). (C-D) Later, *PASPA3* expression and PCD spreads to the meristematic zone (dashed golden bracket and golden arrowheads) as runaway PCD. (E) This leads to the previously described two-site PCD pattern. Scale bar: 50 µm. (F-J) Longer time-course imaging of a line containing the tonoplast integrity marker (ToIM, *pPASPA3::GFP-P2A-spRFP-AFVY*, cytosol - green, vacuolar lumen - magenta). The mixing of the two fluorescent signals visualizes vacuolar collapse as PCD hallmark. Arrowheads delineate dying root cap cells in either the first (trimming, white), second (first runaway, gold) or third (second runaway, blue) cell death zone. Developing and established zones are delineated by similar color-coded brackets. The final panel also shows the shedding of the last few living cells of the first layer (golden bracket). Asterisks indicate a buildup of auto-fluorescent deposits within the stele. Scale bar: 50 µm. (K) Graph detailing the gradual disappearance of cell nuclei within the root cap during the full time-course experiment depicted in (A-E). Each point corresponds to the position of a cell nucleus moments before degeneration (15-minute resolution). Positions were mapped relative to the position of the root tip (0, 0). Dashed lines represent the outlines of the root. Colors correspond to the time at which the nucleus disappeared (observation started after 48 hours), shapes indicate cell death zone membership.

We used the binary readout of intact versus disrupted nuclei in *pSMB::NLS-GFP* lines to plot the timing of cell death events in a two-dimensional graph, which clearly shows that trimming PCD occurs prior to 70 HAT only in the distal LRC, further than 400 μm away from the root tip (Figure 2K, Movie 4, square symbols). From 70 HAT onwards, LRC cells closer to the root tip started to die in the more erratic runaway PCD pattern, effectively disposing of the outermost (L) Graph correlating the final length of dying cells and their distance to the root tip. Quantification based on the full time-course experiment depicted in (F-J). Each point plots the final length of the dying cell (15-minute resolution) versus the distance to the root tip. Dashed lines serve as a visual aid to discern different clusters (i.e. PCD zones). Colors correspond to the time at which the vacuole collapses (observation started after 72 hours), shapes indicate cell death zone membership. Additional replicates in Supplementary Figure S1.

LRC layer covering the meristem (Figure 2K, Movie 4, round symbols). This led to appearance of the 2-ring pattern of pPASPA3 expression denoting a “PCD site I” and a “PCD site II” that had been described for 5-day old seedlings (Fendrych et al., 2014), compare also Figure 1A. To investigate the size distributions of cells undergoing cell death, we measured the final length of dying cells in *a pPASPA3::ToIM* line (Figure 2L, Supplementary Figure S1). We found that the length of LRC cells that undergo trimming PCD varies between 50 and 150 μm, with a tendency to increase with seedling age, reflecting the increasing growth rate and meristem size during the first days of root growth (Perilli et al., 2012). LRC cells covering the meristem stay shorter before they are eliminated by runaway PCD, and shedding columella cells are even shorter when they die (Figure 2L, Supplementary Figure S1).

In summary, the root cap starts a trimming PCD in the first, embryonically conceived root cap layer at a seedling age of about 30-40 hours, coinciding with the onset of cortex differentiation and the establishment of the root transition zone (Salvi et al., 2020). For the next 30-40 hours, trimming PCD controls the lengthwise extent of the LRC, before the first root cap layer initiates turnover by runaway PCD. With the shedding the most basal LRC cells and adjacent columella cells at about 120 HAT, the first root cap turnover cycle is completed.

### Continuous trimming PCD and periodic runaway PCD control root cap size and layer turnover

Prior studies in Arabidopsis have shown that the length of the LRC is fairly constant and is coupled via hormonal signals to the size of the meristem (Di Mambro et al., 2019), although meristem and root cap size can be uncoupled by mutation of SMB (Fendrych et al., 2014). To gain a quantitative understanding of how both trimming and runaway cell death contribute to LRC size control, we monitored the rates at which fluorescently labelled nuclei disappeared after nuclear envelope breakdown in *pPASPA3::NLS-YC3.6* seedlings. YC3.6 is a FRET-based biosensor for calcium ions (Nagai et al., 2004), but here we used it here merely as a nuclear localized fluorescent reporter to visualize nuclear envelope breakdown as proxy for PCD execution (Wang et al., 2024). Growing root tips of *pPASPA3::NLS-YC3.6* seedlings were tracked from 48 HAT until 120 HAT on the vertical Zeiss LSM900 (Supplemental Figure S2, Movie 5). Consistent with our previous experiments, we observed the turnover of the first root cap layer during this time span. Remarkably, milestone events such as the initiation of runaway PCD appeared to be quite regular across biological replicates, and the first runaway process preceded the second one by about 30 hours (Figure 3A). Quantification of the rates at which cells disappeared across different zones revealed that trimming cell death occurred at a near-constant rate (Figure 3B, Movie 4). The zone of trimming death remained like a “standing wave” in the same root zone, as dying cells were quickly replaced by new cells moving into the trimming death zone like on a conveyor belt (Movie 5). Runaway cell death started at around 80 HAT and then tapered off as cells within the outermost layer were being depleted (Figure 3B, Movie 5).

**Figure 3:**
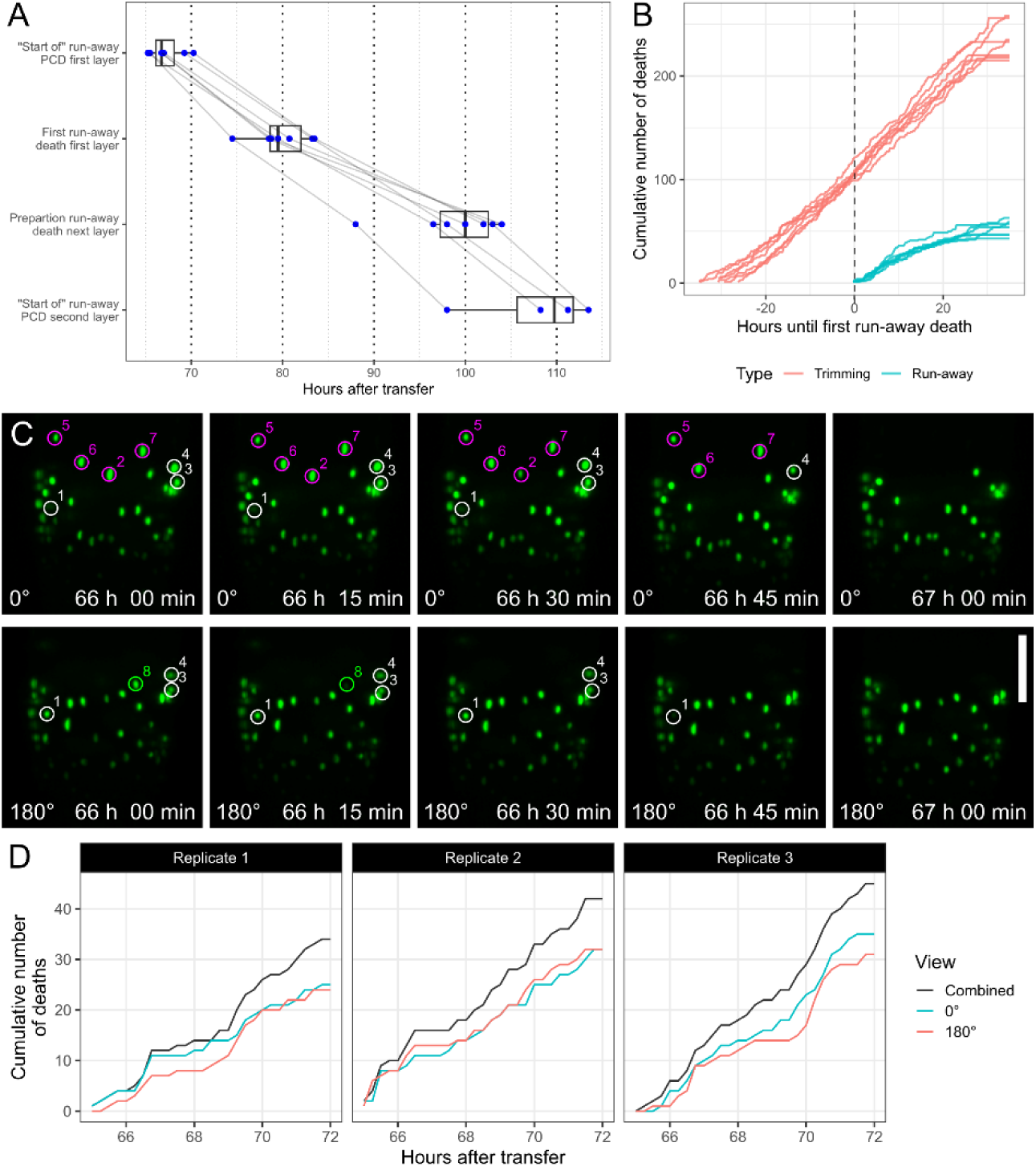
Coordination of trimming and runaway PCD facilitates the elimination of LRC layers. (A) Order of events occurring during several time-course experiments, due to technical limitations the last event was not always reached. Blue dots represent data points from individual seedlings connected by lines (n = 7). Boxes contain the middle 50 percent of the data with a black bar indicating the median, error bars visualize the data spread. (B) Quantification of the number of deaths over time during the long time-course experiments (n = 7). The two cell death zones were monitored separately. To account for the minor developmental differences apparent in (A) times were normalized to the time of the first runaway cell death. (C) Time-course imaging (∼ 8 hours) of growing *pPASPA3::NLS-YC3.6* roots performed on a light sheet fluorescence microscope. Images were taken from two opposing sides (at 0° and 180°). The disappearance of nuclei was assessed using both views. Colors indicate whether the event was unique to one view (0° - purple, 180° - green) or could be corroborated by both views (white). Scale bar: 50 µm. (D) Quantification of the number of trimming deaths observed during several time-course experiments performed on the light sheet fluorescence microscope (n = 3). Every replicate was quantified three times: Using only the information from singular views (at 0° and 180°) and using the combined information from both views.

However, because quantifications were based on maximum intensity projections, it was not possible to unmix the contributions of different LRC layers to the overall PCD rates measured. A limitation of standard CLSM is that only the side of the root pointing towards the objective can be imaged at high quality; fluorescent nuclei from the far side of the Arabidopsis root become too weak and blurry to be faithfully analyzed in living samples. Therefore, CLSM-based imaging cannot record LRC cell death events around the entire root circumference. To overcome these limitations, we repeated the experiments using a light sheet fluorescence microscope (LSFM) to image fully immersed seedlings from several angles (Valuchova et al., 2020; Valuchova et al., 2022). By combining the information from different angles (0 degree and 180 degree), we obtained a 360-degree view of cell death on the root surface (Figure 3C, Movies 6 and 7). Quantification of three independent roots confirmed the expected underestimation of the total number of dying LRC cells in CLSM experiments (Figure 3D). Importantly however, estimations based on single views appeared to be a good proxy for the overall cell death rates, confirming that trimming cell death occurs at a constant, linear pace. Taken together, a continuous ‘standing wave’ of trimming PCD maintains lengthwise LRC extension, coupling it to meristem size. In addition, periodic runaway PCD events occurring at intervals of about 30 hours remove most of the outermost LRC layer down to the columella root cap, which is finally removed by a combination of PCD and sloughing.

### Root cap organ integrity is maintained during root cap layer turnover

Live-cell imaging of root cap turnover is challenging due to the long time intervals in between successive periods of runaway PCD, and because trimming cell death occurs simultaneously in overlaying cells of successive LRC layers. To overcome these challenges, we applied morphometric 3-dimensional (3D) modelling of root cap layer turnover over time. We imaged three individual living roots expressing a plasma-membrane reporter under a ubiquitous promoter (*pH3.3::EYFP -NPSN12*) in 12-hour intervals starting at 72 hours (Figure 4A) over the course of five days. Three-dimensional CLSM Z-stacks were loaded into Ilastik (Berg et al., 2019) for pixel classification and boundary-based segmentation, after which the resulting segmentation files were loaded into MorphoGraphX (Barbier de Reuille et al., 2015; Strauss et al., 2022) to produce 3D meshes for downstream analyses (Figure 4B-L, Supplementary Figure S3A-L). Owing to the thickness of the root, only slightly more than half of the root diameter could be imaged with sufficient quality for segmentation of cells, and the resulting 3D models did not cover the full root diameter. Nevertheless, the models revealed that the root meristem was always covered by LRC cells. The 5-day time course covered three subsequent runaway PCD events, which effectively removed three successive LRC layers. In the past, different numbering systems have been applied to root cap layers, e.g. alphabetical (Dubreuil et al., 2018), numerical (Kumar and Iyer-Pascuzzi, 2020; Shi et al., 2018; Unterholzner et al., 2026), or alphanumerical (Bennett et al., 2014; Shin et al., 2025). These designations are most often relative for layer positions at a given time point of post-embryonic development. To unify nomenclature, we propose an absolute ontogenetic numbering of root cap layers: Layer #1 is the outermost root cap layer already present in the embryo and the first layer to be removed by PCD and sloughing in 5-day old seedlings (Figure 4F). Layer #2 is the next-younger root cap layer, also already formed in the embryo, and removed in 7-8 day-old seedlings (Figure 4J-L). Layer #3 and subsequent layers are conceived post-embryonically, and removed in successive intervals of LRC runaway PCD and columella sloughing.

**Figure 4:**
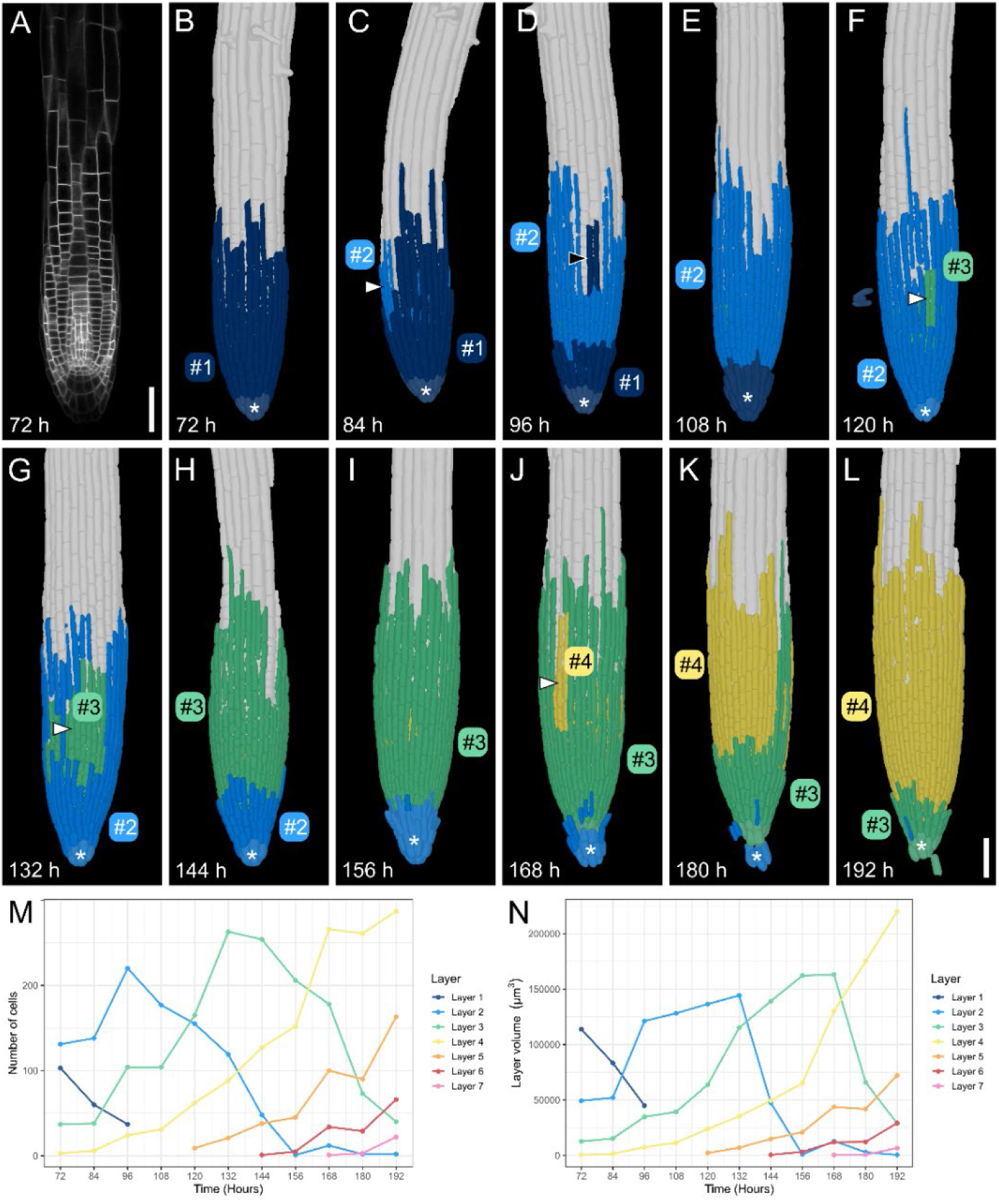
Root cap layer changeover safeguards root cap organ integrity in wild-type plants. (A) Confocal median section of a three-day old wild-type root carrying a plasma membrane marker (*pH3.3:: EYFP-NPSN12*) from a Z-stack that was used for 3D modelling. Note that the signal is much dimmer in the columella, likely due to the presence of starch granules. Scale bar: 50 µm. (B-L) 3D models representing the growth of an individual wild-type root during a multi-day time-course experiment. Different LRC layers are indicated by “#” labels and different colors (color legend see M); the epidermis is depicted in white. The unsegmented columella is marked with an asterisk and colored in a lighter shade. White arrows indicate areas where runaway cell death has exposed the next underlying LRC layer. The black arrow indicates an area that remains covered, likely because removing it would expose the underlying epidermis. Scale bar: 50 µm. (M) Quantification of the number cells in each root cap layer based on the 3D models in (B-L). (N) Quantification of total root cap layer volumes based on the 3D models in (B). For additional replicates, see Supplementary Figure S3.

Importantly, runaway PCD only deleted cells that overlayed younger LRC cells (Figure 4B-L, Supplementary Figure 3A-L, white arrowheads). By contrast, in gaps of the underlying root cap layer that can be caused by irregular formative epidermis/LRC stem cell divisions, runaway PCD of the overlying root cap cells was delayed (Figure 4B-L, Supplementary Figure 3A-L, black arrowheads) until they had reached the end of the meristem. Therefore, the spatial modulation of LRC PCD execution appears to be determined by the identity of the underlying cells: LRC cells overlying epidermal cells are deleted once these epidermal cells reach the elongation zone, while LRC cells overlying the next-younger root cap layer are deleted as soon as this younger layer is maturing and covering the meristem. This tight regulation of runaway PCD effectively maintains root cap organ integrity, and avoids the exposure of meristematic epidermal cells to the rhizosphere.

Using the spatial data contained within the models, we were able to quantify both the cell number (Figure 4M) and volume (Figure 4N) of each modelled root cap layer. These data showed that a layer’s cell number peaked at a given time point, but also that a layer’s volume had a buildup phase, then plateaued, and finally declined (Figure 4N). The buildup phase corresponded to the formation and maturation of a layer when it was still covered by the outer LRC layer. Once the first cells of the younger layer had reached the elongation zone, they started executing the continuous trimming PCD process, while the overlying outermost LRC cells were removed by runaway PCD. Due to the time-intensive modelling process, we had to restrict the morphometric analyses to three individual roots (Figure 4, Supplementary Figure S3). However, as data across replicates were consistent, we conclude that the pattern of coordinated trimming and runaway cell death in consecutive LRC layers represents the coordinated trimming and runaway cell death in consecutive LRC layers represents the mechanism of maintaining LRC size and layer turnover. While continuous trimming death ensures epidermal cells in the elongation zone are uncovered to be able to freely elongate (Fendrych et al., 2014), the periodic initiation of runaway PCD events removes most of the outer LRC layer to achieve layer turnover. Morphometric modelling revealed an intricate cell death patterning that ensures root cap organ integrity during LRC layer turnover, keeping meristematic cells always covered by at least one root cap layer.

### The timing of runaway cell death is controlled by SOMBRERO

The NAC transcription factor SMB has been shown to control the timely preparation and execution of LRC PCD at the start of the root elongation zone, thereby restricting LRC size to the meristematic region: In *smb-3* mutants, LRC cells fail to be trimmed away by PCD in a timely manner and as a consequence reach far into the elongation zone, especially under root-growth restricting conditions such as brassinazole treatment (Fendrych et al., 2014) or growing roots inside of agar medium (Figure 5A). As previous analyses had reported additional LRC layers covering the root meristem in *smb-3* mutants (Willemsen et al., 2008), we wondered if not only trimming, but also runaway cell death was affected in *smb-3* mutants.

**Figure 5:**
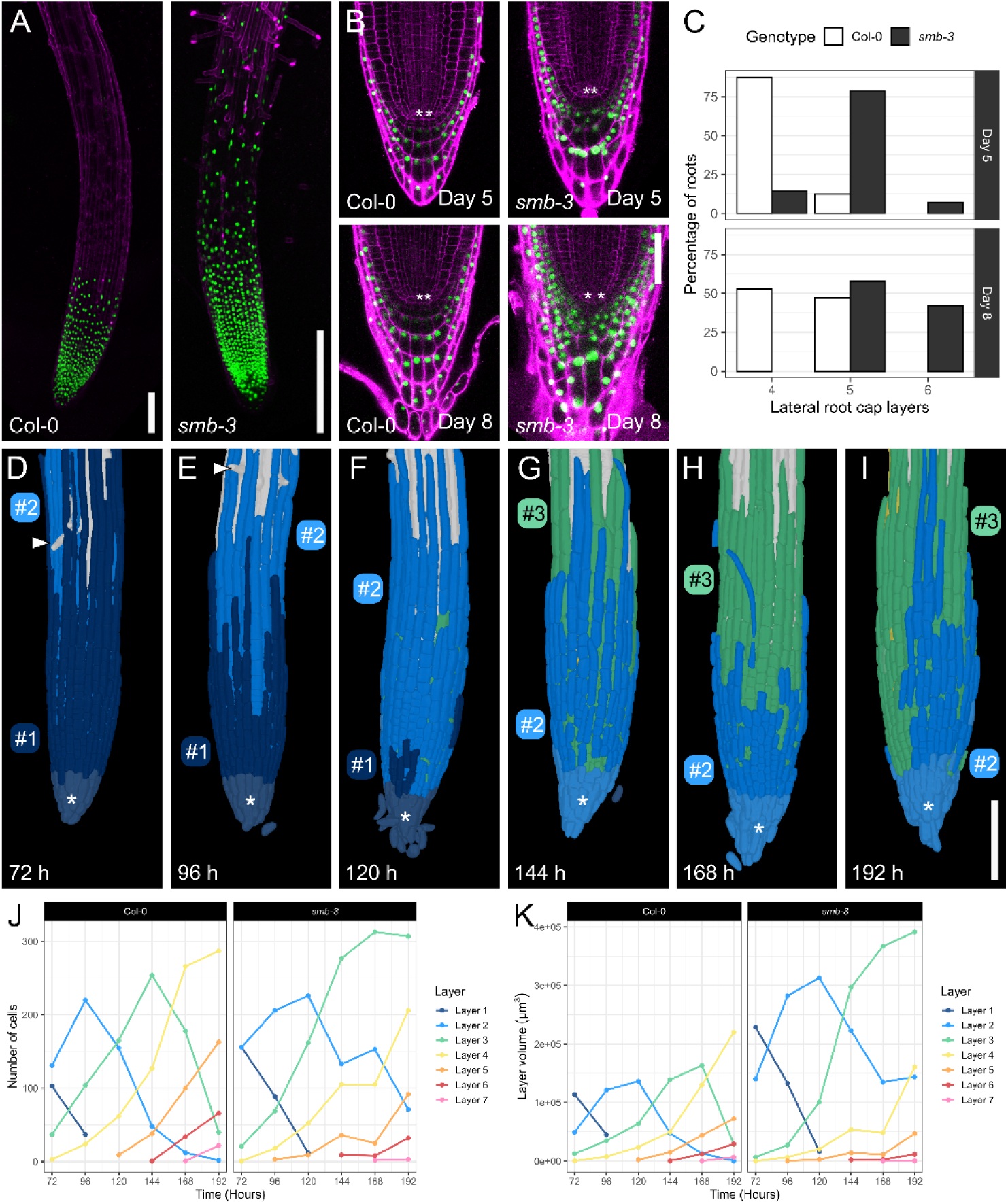
Root cap layer changeover through trimming and runaway PCD is dysregulated in *smb-3* mutants. (A) Maximum intensity projections of propidium iodide-stained (magenta) 5-day old wild-type and *smb-3* seedling roots grown inside 0.5% agar medium to slow down root growth. The root cap-specific reporter *pSMB::NLS-GFP* (green nuclei) shows that under these conditions, *smb-3* root cap cells do not undergo trimming PCD and cover the epidermis well into the root hair zone. Scale bar: 100 µm. (B) Single optical section of 5-day old roots tips of the transcriptional reporter lines shown in (A), but grown on top of vertical agar plates. Accumulation of excess root cap layers around the *smb-3* meristem caused by delayed runaway PCD. Asterisks mark the cells belonging to the quiescent center. Scale bar: 50 µm. (C) Quantification of the number of LRC layers in wild-type and *smb-3* roots in 5-day old (n_WT_ = 16, n_MUT_ = 14) and 8-day old seedlings (n_WT_ = 17, n_MUT_ = 26). Fisher’s exact tests indicated a significant difference between the genotypes in both experiments (p_5DAYS_ < 0.0005, p_8DAYS_ < 0.000005). (D-I) 3D models representing the growth of a single *smb-3* root during a multi-day time-course experiment. Different LRC layers are indicated by “#” labels and different colors (legend see panel J); the epidermis is depicted in white. The unsegmented columella is marked with an asterisk and colored in a lighter shade. White arrows indicate root hairs penetrating the abnormally large LRC. Scale bar: 100 µm. (J) Quantification of the number cells in each root cap layer based on the *smb-3* 3D models in (D-I). The representative wild-type root featured in Figure 4 (left graph) is contrasted with the data obtained from the *smb-3* root (right graph). (K) Quantification of total root cap layer volumes based on the 3D models in (D-I). The representative wild-type root featured in Figure 4 (left graph) is contrasted with the data obtained from the *smb-3* root (right graph).

After confirming the presence of additional LRC layers in *smb-3* (Figure 5B-C), we employed MorphoGraphX modelling to visualize the dynamics of root cap layer turn-over in two *smb-3* root tips (Figure 5D-I, Supplementary Figure S4). Contrary to wild-type roots (Figure 4), the root cap of *smb-3* roots covered the entire length of the epidermis within the field of imaging. Analyses of the cell numbers and layer volumes revealed runaway cell death did take place in *smb-3* roots, albeit much delayed when compared to wild-type roots (Figure 5J-K, Supplementary Figure S4G-H). Within the observed time window, the total number of cells across different layers was higher and the volume seemed to be unbounded by the regulatory constraints seen in wild-type roots.

These results demonstrate that *smb-3* shows both a delayed trimming cell death and a delayed runaway cell death, increasing both the longitudinal extent of the root cap as well as the total number of root cap layers, cell numbers, and total volumes during root development.

### Precocious runaway cell death triggers root cap regeneration in the epidermis

The elongated root cap in *smb-3* mutants has a negative effect on cell elongation in the epidermis and on overall root growth, suggesting that timely root cap elimination at the start of the root elongation zone is important for optimal root growth (Fendrych et al., 2014). However, it remains unclear why the Arabidopsis root cap is never shorter than the meristem, and meristem coverage by the root cap is tightly controlled even during layer turnover To address this question, we made use of a transgenic Arabidopsis line expressing the cell death-promoting NAC transcription factor ANAC046 tagged with mTagBFP2 under a root cap-specific dexamethasone-(DEX-) inducible promoter, as well as a control line expressing NLS-mTagBFP2 instead of ANAC046 (Nemec-Venza et al., 2026). Into these backgrounds, we introgressed a WOX5 reporter (*pWOX5::ER-GFP*) to visualize the quiescent center (Xu et al., 2006), and a plasma-membrane marker (*pUBQ10::3*mCherry-SYP122*) to be able to image cellular patterns during long-term live-cell imaging (Wang et al., 2024). We then imaged 4-day old seedlings for 4 days after the addition of DEX to the medium, and then for another 3 days after transferring the seedlings back to regular medium.

In the control line, all root cap cell nuclei strongly expressed NLS-mTagBFP2 within 24 hours of induction, and this expression faded away again within 48 hours after transfer to medium without DEX (Figure 6A). By contrast, in the ANAC046-mTagBFP2 lines, most of the root cap cells underwent cell death within 24 hours, showing that ANAC046 expression is sufficient to induce a root cap-wide precocious runaway PCD (Figure 6B). Interestingly, new root cap cells marked by mTagBFP2 expression appeared during the time course close to epidermal cells in the lower part of the root meristem (Figure 6B). To investigate this phenomenon more closely, we repeated the time lapse imaging with higher time resolution on the vertically mounted LSM900. This analysis revealed that precocious root cap cell death triggered formative divisions in underlying epidermal cells, regenerating new root cap cells that started to express ANAC046-mTagBFP2, to in turn undergo cell death some 5-6 hours later (Figure 6C-D, Movie 8).

**Figure 6:**
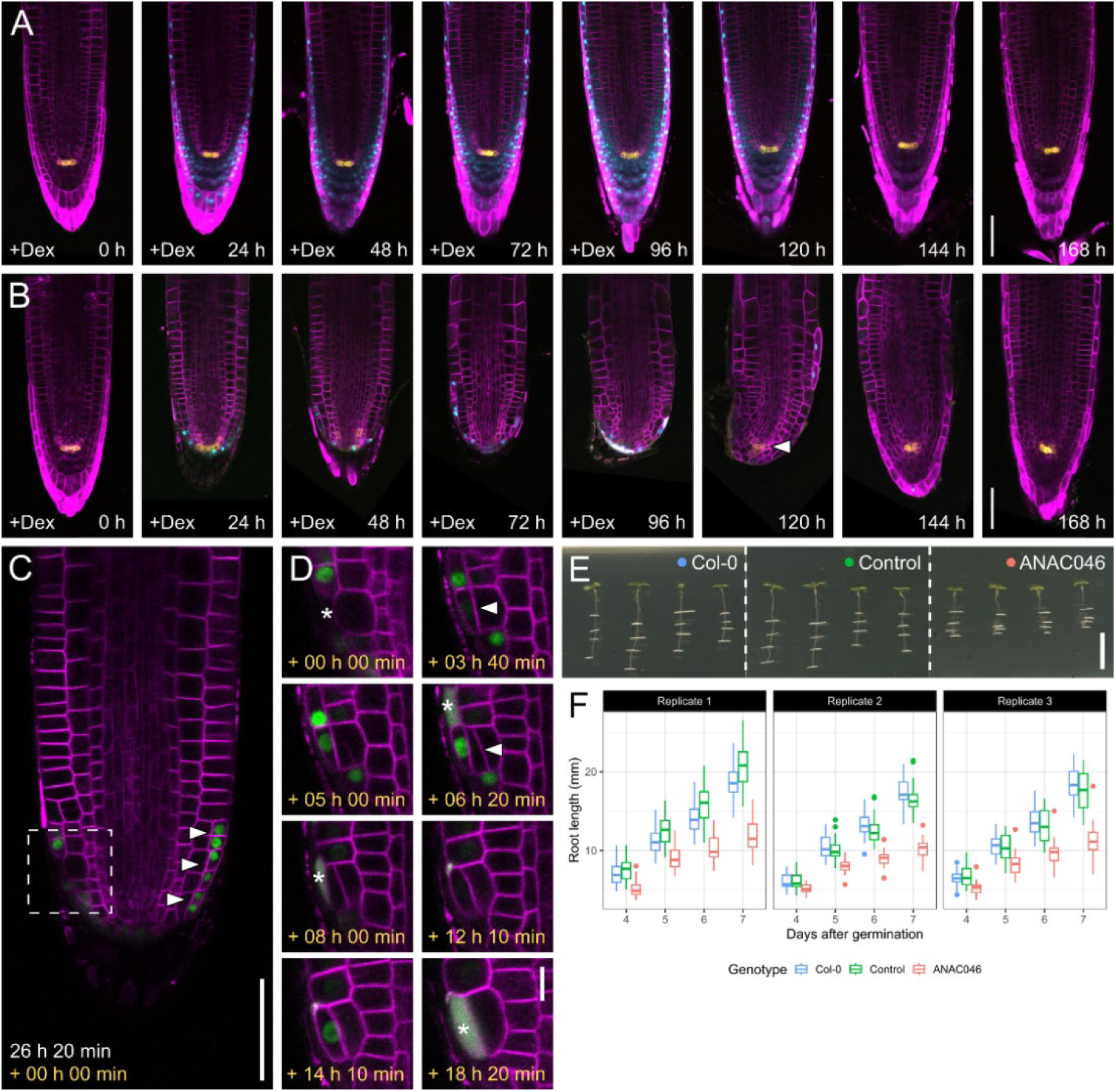
Continuous ablation of the root cap impedes root growth and triggers regenerative divisions in the epidermis. (A-B) Single optical sections taken from z-stacks acquired at 24-hour intervals showing the effects of dexamethasone (Dex) induction on the root of the inducible control line *pSMB::GRLhG4>>pOP6::NLS-mTagBFP2* (nuclear cyan signal) in (A) and the inducible PCD line *pSMB::GRLhG4>>pOP6::ANAC046-P2A-mTagBFP2-NLS* (nuclear cyan signal) in (B). Two additional marker constructs were introduced by crossing: *pWOX5::ER-GFP* (quiescent center, yellow)*; pUBQ10::3*mCherry-SYP122* (plasma membrane, magenta). (A) Cyan *NLS-mTagBFP2* signals become visible within 24 hours of Dexamethasone (Dex) induction, and the signal persists more than 24 hours after Dex removal Scale bar: 50 µm. (B) Dex induction of ANAC046 kills most of the root cap within 24 hours. After removing Dex, the root cap regenerates within 48 hours. The white arrowhead indicates the re-establishment of the quiescent center through the re-activation of *WOX5* expression. Scale bar: 50 µm. (C) Time-course experiment showing the effects of root cap ablation in *pSMB::GRLhG4>>pOP6::ANAC046-P2A-mtagBFP2-NLS* (root cap cell nucleus, green); *pUBQ10::3*mCherry-SYP122* (plasma membrane, magenta) roots during dexamethasone treatment. Arrowheads point to new root cap cells. Time after Dex treatment printed in white, subsequent time course time points in gold. Scale bar: 50 µm. (D) Detailed view of the zone delineated in (C). Over time new root cap cells are formed by formative periclinal divisions in the exposed epidermis (arrowheads), to be subsequently eliminated (asterisks). Scale bar: 10 µm. (E) Growth experiment showing the effect of continuous root cap removal on root growth. Image of seven-day-old seedlings after a three-day treatment with dexamethasone. Horizontal markings indicate the position of the root tip after 0 hours (four days after transfer), 24 hours, 48 hours, and 72 hours after treatment. Leftmost panel: wild-type Col-0; middle panel: *pSMB::GRLhG4>>pOP6::NLS-mtagBFP2*(Control); rightmost panel: *pSMB::GRLhG4>>pOP6::ANAC046-P2A-mtagBFP2-NLS* (Ablation). Scale bar: 10 mm. (F) Quantification of the growth experiment shown in (E). Continuous root cap ablation significantly represses root growth (see also Supplementary Figure S5).

These regeneration divisions affected meristem patterning: During the 4-day DEX treatment, the WOX5 marker first lost its focused expression in the quiescent center, and then disappeared altogether (Figure 6B). However, already 24 hours after transfer to DEX-free medium, a new WOX5 domain appeared, marking the re-forming quiescent center (Figure 6B, white arrowhead). Furthermore, a morphologically recognizable new root cap had already re-formed between 24 and 48 hours after transfer to plates without DEX (Figure 6B), demonstrating the remarkable speed of root cap regeneration after removal of the root cap by unrestricted PCD.

To assess the consequences of unrestricted runaway root cap cell death triggered by inducible ANAC046 expression, we measured root lengths of 4 day-old seedlings at 0, 1, 2, and 3 days after DEX induction, revealing that roots expressing ANAC046 in the root cap were shorter than control roots (Figure 6E-F). Plotting root growth rates showed that inducible expression of ANAC046 expression caused significantly slower root growth (Supplementary Figure S5). Taken together, our results show that precocious runaway PCD events occurring next to meristematic epidermal cells caused a rapid induction of formative divisions to regenerate the lost root cap. Incessant unrestricted runaway cell death caused by inducible ANAC046 led to a depletion of the quiescent center and severely impeded root growth. These results suggest that during root cap turnover, runaway cell death has to be timed such that it only occurs when the underlying next-younger root cap layer has already grown sufficiently to cover the meristematic epidermis. This regulated turnover pattern ensures that PCD is not executed in the proximity to regeneration-competent meristematic epidermal cells, to avoid triggering regenerative divisions with negative consequences for root morphogenesis and growth.

## Discussion

Over the last decade, detailed morphometric analyses of plant organs supported by software for cell segmentation and lineage tracking on curved surfaces and in 3D have significantly advanced our quantitative understanding of plant development (Strauss et al., 2022). These approaches have been successfully applied across a variety of species and organs, most notably in *Arabidopsis* embryos (Yoshida et al., 2014), growing leaves (Kierzkowski et al., 2019), anthers (Silveira et al., 2025), ovules (Vijayan et al., 2021), and roots (Liu et al., 2022; Montenegro-Johnson et al., 2015), providing critical insights into the spatiotemporal dynamics of cellular development and tissue morphogenesis. However, live imaging with 3D cellular resolution over extended periods of development remains challenging and therefore rare (Silveira et al., 2025). Moreover, due to its transient nature and multi-layered morphology surrounding the rapidly growing root tip, the root cap has proven particularly challenging to image in three dimensions over time. As a consequence, the principles governing root cap turnover by coordination of cell death and layer sloughing had not been fully understood.

This work provides a four-dimensional analysis of the Arabidopsis root cap turnover, from the onset of post-embryonic PCD through the first successive cycles of layer replacement. Our analysis reveal that there are three different PCD processes involved in Arabidopsis root cap turnover: First, there is the previously described continuous “trimming PCD” that is deleting always the last cell in a root cap cell file at end of the meristematic zone (Fendrych et al., 2014). Based on low-resolution stereomicroscopic imaging, trimming PCD had been suggested to occur periodically every 4 hours in groups of synchronously dying cells (Xuan et al., 2016). By contrast, at cellular resolution, our measurements did not reveal discrete pulses in trimming cell death. Instead, PCD events were observed to accumulate approximately linearly, suggesting that trimming PCD under our growth conditions occurs at a steady rate. Next to this continuous trimming PCD, we identified an additional, divergent cell death process: In cycles of about 30 hours, spatial PCD patterns change fundamentally from the cell-by-cell trimming PCD to a spatially less organized “runaway” PCD that rapidly removes most of the LRC cells flanking the meristem. Finally, below a previously described “cleavage point”, basal LRC and adjacent columella cells are separating from the underlying root cap layer (Goh et al., 2022). These cells are released as a layer of border-like cells into the surrounding rhizosphere (Durand et al., 2009), and undergo autophagy-promoted PCD during and after this shedding process (Feng et al., 2022; Huysmans et al., 2018).

Our long-term time lapse analyses showed that the ontogenetically first root cap layer (layer #1) that is already conceived in the embryo (Willemsen et al., 2008), is removed by runaway cell death and columella sloughing between 4-5 days after germination. The next layer #2, also of embryonic origin, is turned over about 30 hours after layer #1, and the first post-embryonically conceived layer, layer #3, is removed another 35 hours after that. These time intervals are in line with earlier reports focusing on the shedding of columella root cap cells (Goh et al., 2022; Kumar and Iyer-Pascuzzi, 2020; Shin et al., 2025). As columella shedding is the penultimate step of root cap layer turnover, followed by PCD of the shed cells (Huysmans et al., 2018), this shows that layer turnover is a regular process repeated every 30-40 hours, in balance with the generation of new root cap layers by the stem cell nice as has been suggested (Dubreuil et al., 2018; Shi et al., 2018).

The longitudinal extent of the root cap is tightly coupled to meristem size, conveyed by hormonal crosstalk of auxin and cytokinin (Di Mambro et al., 2019). This association is disrupted in the *smb-3* mutant, where the root cap size is increased, but meristem size is not (Fendrych et al., 2014), suggesting that the auxin-cytokinin communication between the root cap and the root proper is not operational in the absence of SMB. As a consequence, the *smb-3* mutant root cap extends into the elongation zone, which causes a reduction of epidermal cell elongation and consequently root growth (Fendrych et al., 2014). These results suggested that a tightly controlled trimming of the root cap by PCD is important to enable optimal root growth.

However, the developmental importance of the root cap covering the meristematic epidermis had remained unclear. Here, we show that the switch from continuous “trimming PCD” to the periodic “runaway PCD” only occurs when the underlying, next younger root cap layer has grown sufficiently to cover the meristematic epidermal cells. Unrestricted runaway PCD by inducible misexpression of the PCD-promoting ANAC046 (Huysmans et al., 2018; Nemec-Venza et al., 2026) leads to a “naked” meristem. Interestingly, precocious LRC PCD next to the highly division-competent epidermal meristem cells closer to the quiescent center triggers a switch from anticlinal amplifying cell divisions to formative periclinal divisions regenerating the missing root cap. Such regeneration divisions had been described following laser-induced cellular ablation in different layers of the root meristem, including the root cap (Marhava et al., 2019; van den Berg et al., 1995). This behavior of cells adjacent to laser-ablated neighbors has been linked to biophysical cues, i.e. that cell wall deformation due to the turgor-loss of the ablated cells is providing cues to the surviving neighbor to initiate regeneration (Anjam et al., 2026; Hoermayer et al., 2020). It is tempting to speculate that not only physical injury, but also turgor loss caused by genetically programmed cell death in the root cap leads to formative divisions in neighboring epidermal cells, given that they retain regenerative capacities. This capacity is higher in epidermal cells proximal to the quiescent center, while more distal cells lose this ability (Anjam et al., 2026).

Our observations that precocious developmentally controlled PCD can trigger ectopic formative divisions extends the regenerative response beyond physical injury. In addition to the recently described mechanical shielding function of the root cap (Nemec-Venza et al., 2026), these results suggest that root cap layer turnover by PCD has to be tightly controlled to prevent the initiation of unintended regeneration responses that might negatively affect root growth.

In conclusion, our results provide a comprehensive analysis of root cap layer turnover in Arabidopsis: Starting with the trimming PCD at the edge of the root cap in 30-hour old seedlings, root cap layer turnover is achieved by a switch to runaway PCD at about 75 hours, followed by shedding of the last living columella cells at around 130 hours. Subsequently, the cycle of trimming PCD, runaway PCD, and columella sloughing is repeated in 30-40 hour intervals. Coordinated with the periodic inception of new root cap layers by the stem cell niche, the coordination of root cap PCD and cell sloughing establish a regular and tightly controlled root cap turnover routine that maintains root cap organ size and integrity so it can fulfil its numerous functions at the growing root tip.

## Acknowledgements

We would like to thank all members of the PCD laboratory for comments and critical feedback on the project and manuscript. This research was financially supported by the European Research Council (ERC) (StG PROCELLDEATH 639234 and CoG EXECUT.ER 864952 to M.K.N.) and the Fonds Wetenschappelijk Onderzoek (FWO, project numbers G041118N, G002620N, and G002120N, to M.K.N., postdoctoral fellowship number 1231223N to T.V., the OMICS@VIB post-doctoral program of the Flemish Institute for Biotechnology (VIB) to M.F. and R.P.K., and the University of Ghent Bijzonder Onderzoeksfonds (BOF postdoctoral fellowship no. 01P06118 to Q.F.). This work was further supported the Czech Science Foundation (23-07969X) to K.R., and the Shandong Provincial Natural Science Fund for Excellent Young Scientists Fund Program (Overseas) (2024HWYQ-060) to Q.F.

## Materials and Methods

### Plant material and growth conditions

All Arabidopsis plants (*Arabidopsis thaliana*) were grown vertically on ½ MS medium (2.15 g MS salts (M0221, Duchefa), 0.1 g/l MES (M1503, Duchefa), 1% (w/v) agar, pH 5.7 adjusted with KOH) under continuous light (120 µmol m^2^ s^−1^) at 22°C. The *smb-3* (SALK_143526C) mutant was obtained from NASC. Other lines were described previously: *pSMB::NLS-GFP*, *pPASPA3::NLS-tdTomato* (Xuan et al., 2016), pPASPA3::ToIM (*pPASPA3::GFP-P2A-spRFP-AFVY)* (Fendrych et al., 2014), *pPASPA3::NLS-YC3.6*, *pUBQ10::3*mCherry-SYP122* (Wang et al., 2024), and *pWOX5::ER-GFP* (Xu et al., 2006). The background of all plants used in this study was Col-0.

### Cloning

The vector pB7-pH3.3::NPSN12-EYFP/Wave131Y was created through Gateway cloning (Invitrogen). Individual components were first amplified by PCR (primers listed in Supplementary Table 1). *pH3.3* was amplified from genomic DNA (Col-0) (P1 + P2), and *NPSN12-EYFP/Wave131Y*, was amplified from U clone DNA (U60291) (Geldner et al., 2009) (P3 + P4, P5 + P6). The amplified fragments were then used for Gateway cloning. In a BP reaction the fragments were combined with the donor vectors pDONRP4-P1R or pDONR207 to create entry clones. The entry vectors were then combined with the destination vector pB7m24GW,3 (Supplementary Table 2) in an LR reaction to create the final expression vector.

The vectors pFASTRK-pSMB:GRLhG4>>p6xOP::NLS-mtagBFP2 and pFASTRK-pSMB::GRLhG4>>p6xOP::ANAC046-P2A-mtagBFP2-NLS were created by GreenGate cloning (Lampropoulos et al., 2013), the individual plasmids that were used during Golden Gate assembly are listed in Supplementary Table 2.

The floral dip method was used to obtain transgenic seeds. Transgenesis was confirmed by identifying red fluorescent seeds under a stereomicroscope or Basta-resistant seedlings on growth medium supplemented with 10 mg/l Basta (J66186.03, ThermoFisher). Experiments were conducted on stable T3 and/or T4 lines carrying a single T-DNA locus (established by segregation analysis).

### High content fluorescence imaging

Seeds were sown in 384-well plates (PhenoPlate 384-well, Revvity), each well containing 100 µl 1/10 MS medium (0.43 g MS salts (M0221, Duchefa), 0.02 g/l MES (M1503, Duchefa), pH 5.7 adjusted with KOH) containing 0.1% agar.

The seeds were left to germinate in the dark at room temperature on the Opera Phenix (Revvity) platform. The built-in preciscan procedure was used to identify rootcap areas on a 5x objective overview image of each well, while collecting the final images were collected with a 20x water immersion objective. Image acquisition and analysis was done using Harmony (Revvity) and Colombus (Revvity). The excitation and emission wavelengths for the experiment are recorded in Supplementary Table 3.

### Confocal fluorescence microscopy

For one-time observations, roots were mounted on slides in liquid medium (1/10 MS salts (M0221, Duchefa), 0.1 g/l MES (M1503, Duchefa), pH 5.7 adjusted with KOH) and observed directly. For propidium iodide staining the seedlings were pretreated with staining solution (liquid medium supplemented with propidium iodide (P3566, ThermoFisher), final concentration of 8 µg/ml) for a minute and then mounted in the same solution.

For time-course imaging experiments the plants were transferred to imaging chambers (Nunc™ Lab-Tek™ Chambered Coverglass, single well, Thermo Fisher), covered with a small block of medium and supplemented with some liquid medium (1/10 MS salts (M0221, Duchefa), 0.1 g/l MES (M1503, Duchefa), pH 5.7 adjusted with KOH) to account for evaporation during the experiment.

To generate the raw images required for 3D modelling one image stack was made every 12 hours (up to 192 hours). Imaging chambers (each containing a single plant) were returned to the original growing conditions in between takes. High-resolution 16-bit (0.4125 x 0.4125 x 0.410 µm^3^ near-cubical voxels) images were captured with a Leica SP8X CLSM (Las-X, v 3.5.0.18371) equipped with a 25X objective (HC FLUOTAR L 25x/0,95 W VISIR). With every image we strived to model roughly 500 µm along the longitudinal axis and 50 µm along the transversal axis of the root.

Live-cell imaging experiments were performed on a vertically mounted LSM800 system (ZEISS) to allow for normal downward root growth. An LED lamp was added to the setup to replicate the continuous light conditions used in other experiments. For tracking the root tip, we used the custom software TipTracker (run in MATLAB R2021a v9.10.0.1602886) (von Wangenheim et al., 2017) in conjunction with the standard ZEN control software (v3.3.89.0008, ZEISS). All images were captured with a 20X objective (Plan-Apochromat 20x/0.8 M27).

The excitation and emission wavelengths for each experiment are recorded in Supplementary Table 3.

### Light sheet fluorescence microscopy

Plants were grown on ½ MS plates (2.15 g MS salts (M0255, Duchefa), 1% sucrose, 0.7% Phyto agar (P1003, Duchefa)) under long day conditions (16:8) at 21°C. Two-day-old seedlings were embedded in a 100/200 µl glass capillary (#701910, BRAND) filled with cooled, yet liquid 5MS medium (2.15 g MS salts (M0255, Duchefa), 5% sucrose, 1% agarose (A9045, Sigma-Aldrich)) spiked with fluorescent beads (F13083, Invitrogen) (ratio of 1:200). The medium was then left to solidify for 5 minutes at room temperature.

Imaging was done on a ZEISS Lightsheet Z.1 system (ZEISS). The capillary was placed into the sample chamber filled with liquid 5MS medium. The sample was then partially extruded from the capillary to expose it to the liquid medium inside the sample chamber. Images were acquired from six different angles (shifted by 60° each time), creating six independent views. 16-bit images were acquired every 15 minutes for 12 hours using 10x/0.2 Illumination Optics for dual-side illumination and 10x/0.5 Detection Optics for detection (dual-track setup, see Supplementary Table 3).

For downstream processing, the image sizes were reduced by downscaling the 16-bit images to 8-bit images, cropping the regions of interest and creating maximum intensity projections. For downstream analysis two representative, opposing views were used for each root. Image series were registered (Descriptor-based Registration) (Preibisch et al., 2010), and views were aligned manually in Fiji (ImageJ, v 1.54f). Nuclei where then tracked across different views manually.

### Image analysis

All microscopy images were processed in Fiji (ImageJ, v 1.54f). When dealing with image series, object registration was done using the Descriptor-based Registration (Preibisch et al., 2010) and/or Fast4DReg (Laine et al., 2019) plugins.

For the tracking of cell nuclei, we relied on TrackMate plugin (v 7.14.0) (Tinevez et al., 2017). For the tracking we used a standard LoG Detector (estimated object diameter of 8 micron) with empirically adjusted quality thresholds for detecting the nuclei and an LAP Tracker for assembling the tracks.

The tracking results were exported as CSV files (spot and track information) and further analyzed in R (v 4.4.1).

### 3D modelling

Pre-processing of the CLSM images was done in Fiji (ImageJ, v 1.54f): Stacks were drift-corrected using StackReg (Rigid Body transformation model) and histogram adjustments were made when appropriate. The pre-processed images were then loaded into Ilastik (v 1.4.0) (Berg et al., 2019) for image segmentation. In the first round of processing, the Pixel Classification workflow was utilized to train a random forest model to identify the cell boundaries and produce probability maps. In the second round of processing the probability maps were fed into the Boundary-based segmentation (with Multicut) workflow to produce the raw segmentation files. For each step, (hyper-)parameters were manually added, removed, or adjusted to account for quality differences in individual images to produce the most optimal results.

The (over-segmented) segmentation files were loaded into LabKit (v 0.4.0) (Arzt et al., 2022) to better assess the results and correct errors. After manual curation the segmentation files were finally loaded into MorphoGraphX (v 2.0 r1-254 on Ubuntu 20.04.6 LTS) (Barbier de Reuille et al., 2015; Strauss et al., 2022) and used to generate 3D meshes (1 µm cube size, three smoothing passes). Finally, the cells were assigned to their respective parent layers using parent labels in MorphoGraphX, and cell numbers and layer volumes were calculated and exported as CSV files for downstream statistical analysis.

### Growth experiments

Fresh, dry seeds of the wild-type (Col-0), control (*pSMB::GRLhG4>>pOP6::NLS-mTagBFP2*) and ablation (*pSMB::GRLhG4>>pOP6::ANAC046-P2A-mtagBFP2-NLS*) line were sown on ½ MS medium and stratified for two days. Seedlings were then grown vertically under continuous light (120 µmol m^2^ s^−1^) at 22°C. After four days, equally sized seedlings of the same line were transferred to ½ MS medium containing 10 µM dexamethasone (D4902, Sigma-Aldrich). The seedlings were then returned to the same growing conditions and left to grow for another three days. Each day the position of the root tip was marked to track the growth of the root. After the experiment the plates were scanned, the marked root segments were measured in Fiji and analyzed in R. A repeated measures two-way ANOVA (R library rstatix v0.7.3, within-subject factor: days, between-subject factor: genotype) was performed to assess the differences in growth rates across different lines upon induction.

### Accession numbers of genes mentioned

*NSP12* – At1g48240, *ANAC046* – AT3G04060, *SMB* – AT1G79580, *SYP122* – AT3G52400, *WOX5* – AT3G11260, *UBQ10* – AT4G05320, *PASPA3* – AT4G04460.

## Movie legends

**Movie 1: Post-germination growth of the radicle, preparation and execution of the first cell death in the root cap.** Time-course imaging experiment in which *pPASPA3::NLS-tdTomato*; *pSMB:NLS-GFP* roots were tracked for up to 48 hours after germination. Scale bar: 100 µm.

**Movie 2: Establishment of different cell death zones in growing roots (Nuclear marker lines).** Time-course imaging experiment performed with *pPASPA3::NLS-tdTomato*; *pSMB:NLS-GFP* roots (starting 48 hours after transfer) demonstrating the establishment of two distinct cell death zones. Scale bar: 50 µm.

**Movie 3: Establishment of different cell death zones in growing roots and shedding (Tonoplast integrity marker line).** Longer time-course imaging of roots (starting 72 hours after transfer) containing a tonoplast integrity marker (ToIM) system (*pPASPA3::GFP-P2A-spRFP-AFVY*). The cytosol is colored green, the vacuolar lumen is colored magenta. Scale bar: 50 µm.

**Movie 4: Quantification of cell death events across the root cap surface.** Quantification of the time-course imaging experiment performed with *pPASPA3::NLS-tdTomato*; *pSMB:NLS-GFP* roots. The leftmost graph details the gradual disappearance of cell nuclei across the root surface in one-hour intervals. Nuclei that disappeared within the highlighted one-hour interval are represented by colored dots. Positions were mapped relative to the position of the root tip (0, 0). The rightmost graph shows the number of deaths over time (cumulative). The two cell death zones were monitored separately. In both panels colors and shapes indicate cell death zone membership.

**Movie 5: Three-day time-course imaging of a nuclear marker line (*pPASPA3::NLS-YC3.6*).** Long time-course imaging of *pPASPA3::NLS-YC3.6* roots used to quantify cell death rates across different cell death zones. Scale bar: 50 µm.

**Movie 6: Light-sheet fluorescence microscopy used for single-sided counting.** Time-course experiment where *pPASPA3::NLS-YC3.*6 roots were imaged from two opposing sides. Individual images are maximum intensity projections of z-stacks. The leftmost image is the raw image; the rightmost image shows the same view with all counting events (death as evidenced by the disappearance of the nuclear localized signal) overlayed (colored dot). Deaths were registered independently (i.e. not considering the opposing view). Scale bar: 50 µm.

**Movie 7: Light-sheet fluorescence microscopy used for double-sided counting.** Time-course experiment where *pPASPA3::NLS-YC3.*6 roots were imaged from two opposing sides. Individual images are maximum intensity projections of z-stacks. The leftmost image is the raw image; the rightmost image shows the same view with all counting events (death as evidenced by the disappearance of the nuclear localized signal) overlayed (colored dot). Deaths were registered using information from both views: Green dots indicate an event unique to that view; yellow dots indicate events that can be corroborated by both views. Scale bar: 50 µm.

**Movie 8: The continuous ablation of root cap cells triggers formative divisions in nearby epidermal cells.** Time-course experiment showing the effects of root cap ablation in *pSMB::GRLhG4>>pOP6::ANAC046-P2A-mtagBFP2-NLS* (root cap cell nucleus, green); *pUBQ10::3*mCherry-SYP122* (plasma membrane, magenta) roots during dexamethasone treatment. See also Figure 6. Scale bar: 50 µm.

## Author contributions

R.A.B. Q.F., M.V.D. performed experiments and conducted downstream data analysis and modelling. V.G. and D.A. coordinated and performed all high-content screening experiments. S.V., P.M., K.R. were involved in the conceptualization and execution of LSFM experiments. Growth experiments were handled by F.D.W.. T.V. established multiple transgenic lines. S.S. and R.S.S. consulted on all image processing and modelling challenges. M.F., R.P.K., R.A.B., and M.K.N. designed and conceptualized the study. M.V.D., Q.F. and M.K.N. assembled the manuscript.

