## Supplementary Figures S1-S5 for "Spatial and temporal control of cell death drives Arabidopsis root cap turnover while maintaining organ integrity"

### Supplementary Figures 1 – 5

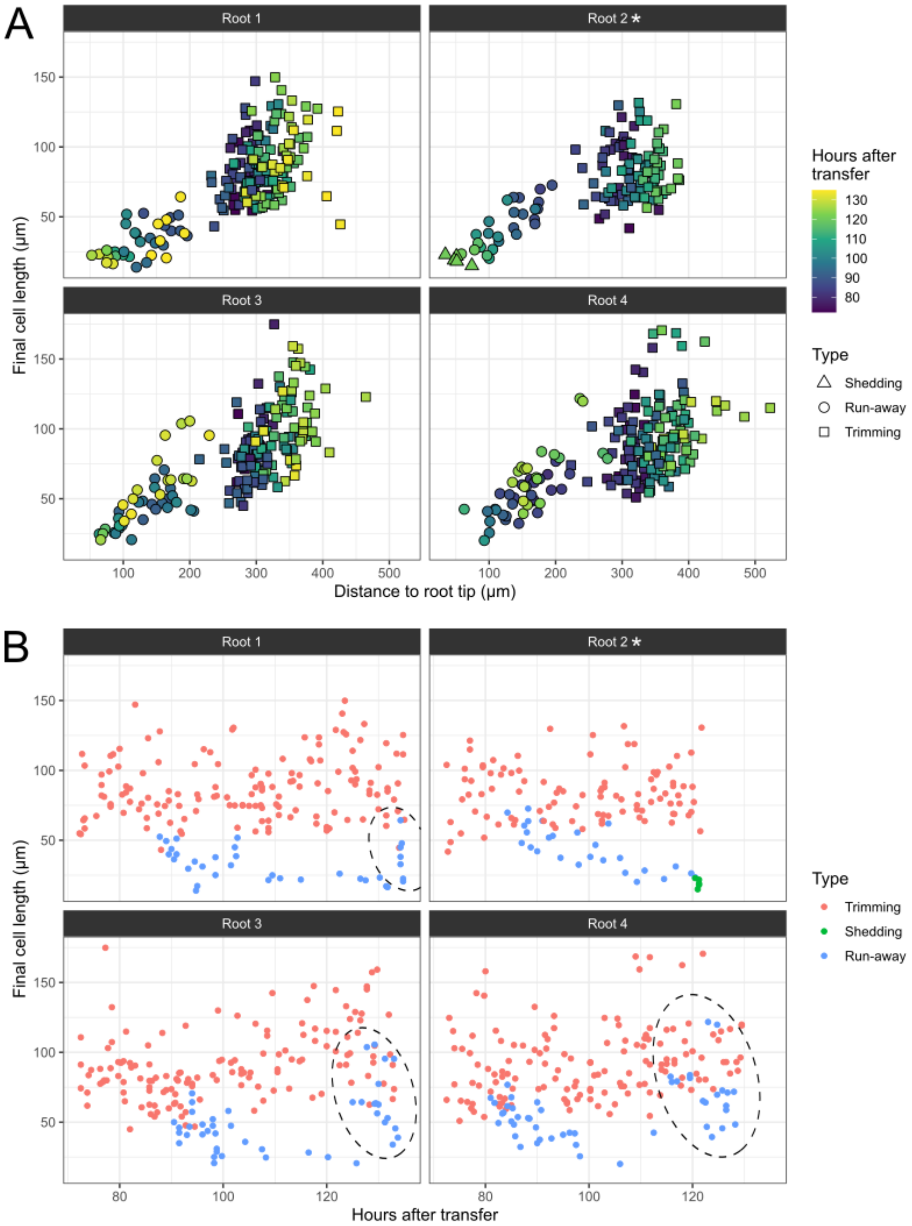


**Supplementary Figure 1: Root cap layers are removed through trimming cell death, run-away cell death and shedding.** (A) Graph correlating the final length of dying cells and their distance to the root tip. Each point plots the final length of the dying cell (15-minute resolution) versus the distance to the root tip. Colors correspond to the time at which the vacuole collapses (observation started after 72 hours, colors scaled according to the length of the longest experiment), shapes indicate cell death zone membership. Each facet represents an independent root/experiment. The replicate used in Figure 2 is indicated with an asterisk. (B) Graph detailing the final lengths of dying cells over time. Colors correspond to the cell death zone in which each death occurred. Each facet represents an independent root/experiment. The replicate used in Figure 2 is indicated with an asterisk. Generally, the length of cells undergoing trimming cell death increases slightly during the observation window used in this experiment. The change is minor but significant ($p < 0.000005$ as assessed by a generalized linear model). The length of cells dying within the run-away cell death zone decreases as the cell death front moves downward. The later increase and subsequent decrease in length (encircled area) corresponds to the next layer undergoing cell death (which starts again higher up the root surface, see also Supplementary Figure 3).

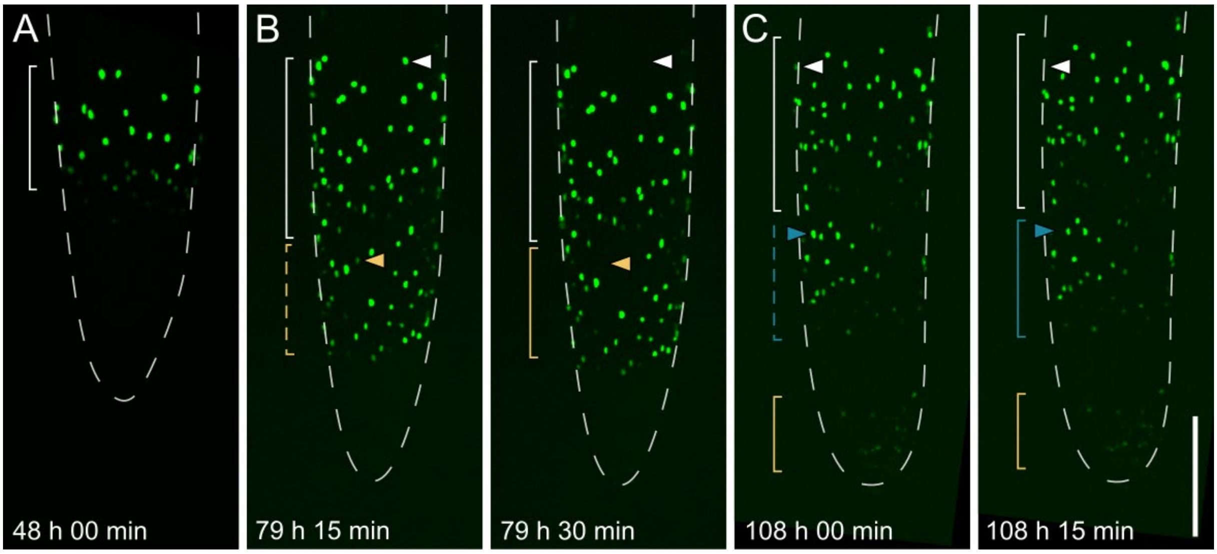


**Supplementary Figure 2: Events occurring during root cap layer turnover.** Images of *pPASPA3::NLS-YC3.6* roots. Each image is a maximum intensity projection of a z-stack. Dashed lines highlight the boundaries of the root. Each image lists the time after transfer. Brackets highlight trimming (white), primary (yellow) or secondary run-away (blue) cell death zones. Instances of cell death observed within these zones are indicated by similarly colored arrowheads. (A) Initially, only one cell death zone is present at the edge of the elongation zone. Instances of cell elimination in this zone are referred to as trimming cell death.
(B) Formation of the first run-away cell death zone followed by the first true run-away cell death. (C) Formation of the next run-away cell death zone followed by the first run-away cell death in this newly uncovered layer. Only a small portion of the previous layer remains at the tip of the root. These cells will either die on the surface or after shedding. Scale bar: 100 μm.

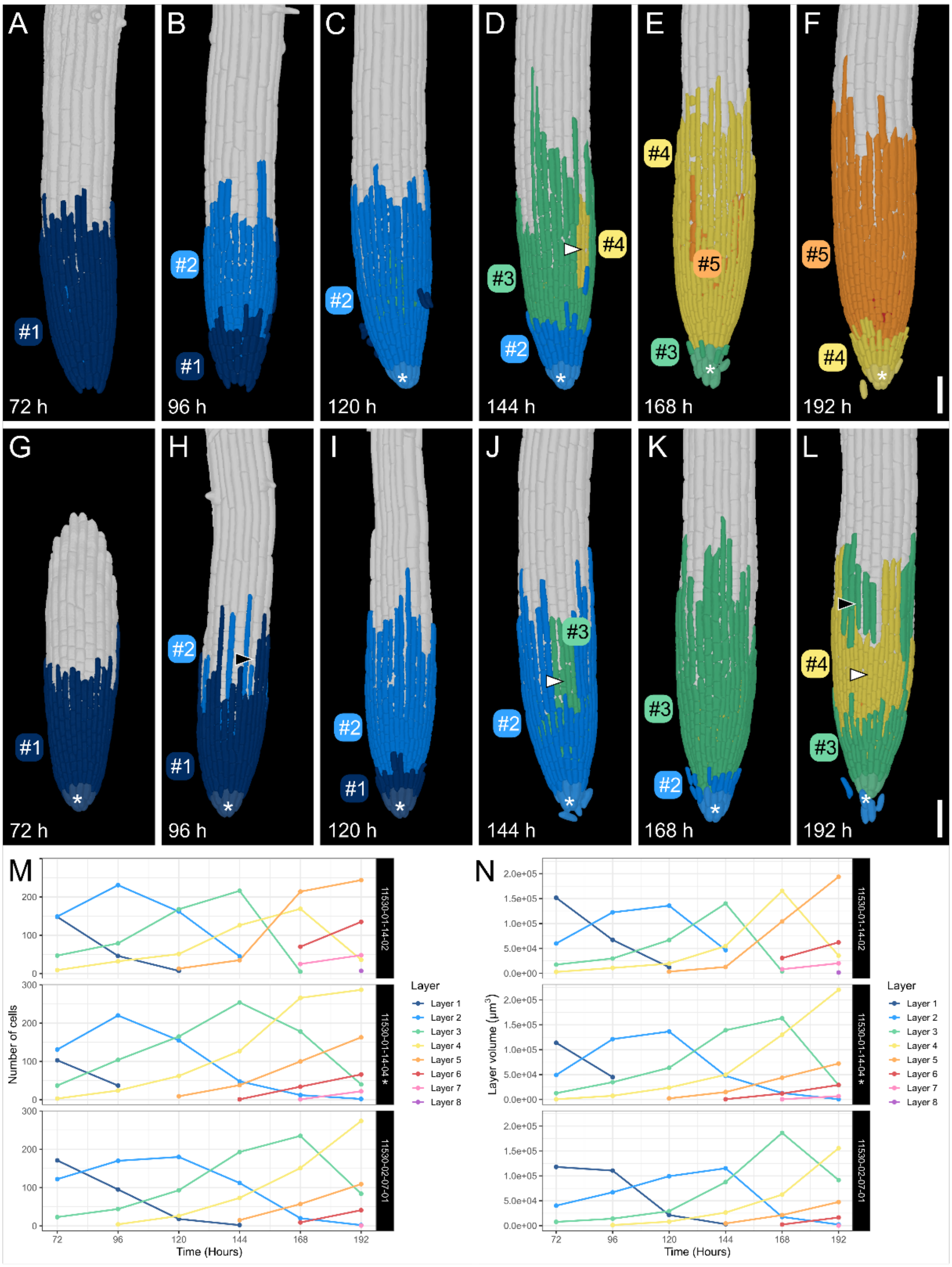


**Supplementary Figure 3: Root cap layer changeover safeguards root cap organ integrity in wild-type plants.** A-L) 3D models representing the growth of two individual wild-type roots (A-F) and (G-L) during multi-day time-course experiments. Different layers of the lateral root cap are indicated by different colors (color legend see panels M-N); the epidermis is depicted in white. The unsegmented columella is marked with an asterisk and colored in a lighter shade. Scale bar: 50 µm. (M) Quantification of the number cells in each root cap layer based on the 3D models in (A-F) and (G-L). The data from the first replicate (Figure 4) is included for comparison (identified by an asterisk). (N) Quantification of total root cap layer volumes based on the 3D models in (A) and (B). The data from the first replicate (Figure 4) is included for comparison (identified by an asterisk).

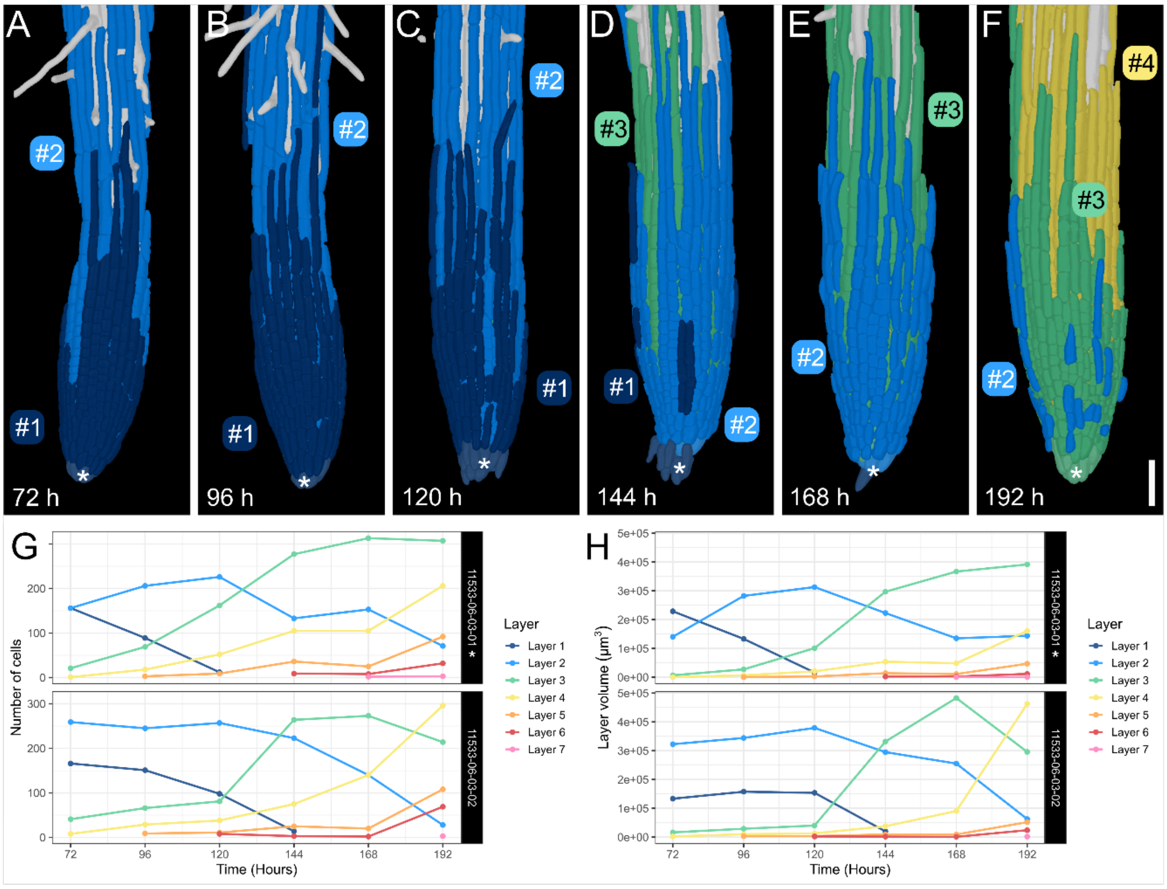


**Supplementary Figure 4: Root cap layer changeover through trimming and run-away cell death is dysregulated in *smb-3* mutants.** (A-F) 3D models representing the growth of a single *smb-3* root during a multi-day time-course experiment (second replicate). Different layers of the lateral root cap are indicated by different colors (refer to panel G or H); the epidermis is depicted in white. The unsegmented columella is marked with an asterisk and colored in a lighter shade. Scale bar: 50 µm. (G) Quantification of the number cells in each root cap layer based on the 3D model in (A-F). The data from the first replicate (Figure 5) is included for comparison (identified by an asterisk). (H) Quantification of total root cap layer volumes based on the 3D models in (A-F). The data from the first replicate (Figure 5) is included for comparison (identified by an asterisk).

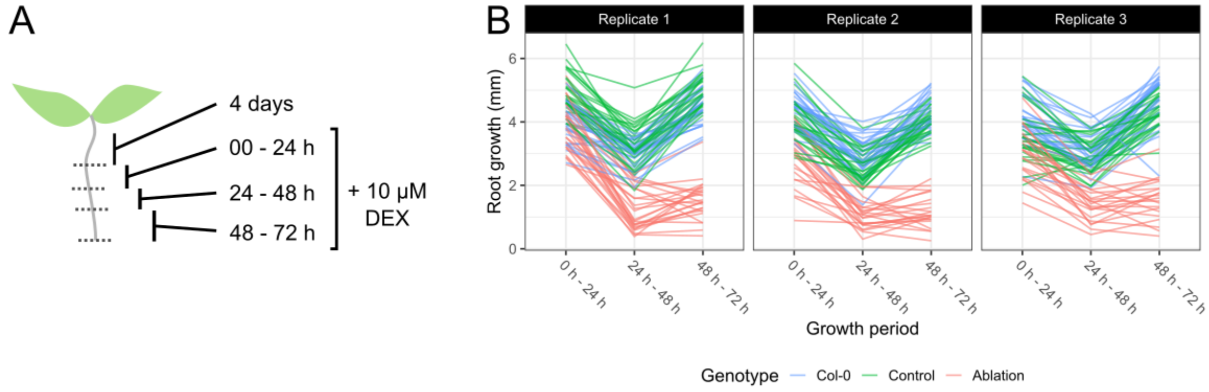


**Supplementary Figure 5: Growth experiment demonstrating the effect of continuous root cap ablation on root growth.** (A) Schematic showing the setup of the root growth experiment. Seedlings (wild-type Col-0, *pSMB::GRLhG4>>pOP6::NLS-mtagBFP2*, or *pSMB::GRLhG4>>pOP6::ANAC046-P2A-mtagBFP2-NLS*) were grown for four days, transferred to medium containing dexamethasone for induction, and then measured over the course of three days. (B) Quantification of root growth during the experiment described in (A). Each facet represents an independent experiment. In all experiments, root growth slowed down in all genotypes during the first 48 hours of induction. In wild-type (Col-0) and control line (*pSMB::GRLhG4>>pOP6::NLS-mtagBFP2*) seedlings root growth was largely restored in the next 24 hours. In the ablation line (*pSMB::GRLhG4>>pOP6::ANAC046-P2A-mtagBFP2-NLS*) root growth did not recover to the same degree, likely due to the strain of having to regenerate a root cap from the precociously exposed, young epidermis. A repeated-measures two-way ANOVA revealed that the observed difference in growth response was highly significant ($p < 0.000005$).
